# Brain state-dependent reorganization of cortex-wide tactile responses in Shank3 mutant mice

**DOI:** 10.64898/2026.12.10.772831

**Authors:** Manuel Ambrosone, Elena Montagni, Tommaso Ulivi, Lorenzo Curti, Alessio Masi, Thomas Kreuz, Anna Letizia Allegra Mascaro

## Abstract

Individuals with autism spectrum disorder (ASD) can be either over- or under-responsive to touch, yet the neural basis of this heterogeneity is poorly understood. Tactile symptoms are particularly common in Phelan-McDermid syndrome (PMS), caused by haploinsufficiency of the synaptic gene SHANK3. Studies in Shank3-mutant mice have focused on local cortical circuits, leaving cortex-wide dynamics and their dependence on brain state largely unexplored. Here we combined whisker-dependent behavior with wide-field calcium imaging of excitatory neurons across the entire dorsal cortex of Shank3b+/− mice, which carry the heterozygous loss found in PMS. Shank3b+/− mice failed to discriminate novel textures despite normal exploration. In awake mice, whisker stimulation evoked weaker contralateral barrel cortex responses, altered adaptation to repeated stimuli and atypical spatiotemporal propagation than in wild-type littermates. Under anesthesia, the phenotype shifted: contralateral activations were largely comparable, whereas responses were enhanced in ipsilateral sensory, associative and motor areas, indicating a loss of spatial specificity. Thus, the same genetic deficit produces cortical hypo- or hyper-responsiveness depending on brain state. These findings identify brain state as a key determinant of sensory phenotypes in Shank3 haploinsufficiency, offering a circuit-level framework for the coexistence of hyper- and hypo-reactivity in ASD.

## Introduction

Autism spectrum disorder (ASD) is a neurodevelopmental condition characterized not only by repetitive behaviors and deficits in social communication [1], but also by prominent sensory abnormalities [2]. Altered sensory processing, including both hyper- and hypo-reactivity to external stimuli, is a core feature of ASD and contributes substantially to cognitive and behavioral dysfunction [3–5]. Among the various sensory modalities affected in ASD, tactile processing is particularly relevant for exploratory behavior and daily functioning.

The rodent whisker-barrel system provides a well-established model to study tactile processing and cortical integration. In the barrel field region of the primary somatosensory cortex (SSp-bfd), whisker deflection evokes structured activity patterns whose amplitude and spread across other cortical regions involved in sensory processing are controlled by excitation/inhibition (E/I) balance and local inhibitory circuits [6]. Sensory processing is inherently dynamic: repetitive stimulation engages adaptive mechanisms that progressively shape cortical responses, enabling efficient filtering of redundant inputs [7]. These dynamics arise from interactions between local and distributed cortical circuits and are strongly modulated by the brain state [8–10].

Among genetic mouse models of ASD, the SHANK3 mutant model is one of the most extensively studied and well-validated. SHANK3 mutations are associated with ASD and Phelan-McDermid syndrome (PMS) and disrupt postsynaptic scaffolding at glutamatergic synapses [11,12]. Consistent with these molecular alterations, mice carrying SHANK3 mutations exhibit synaptic dysfunction [13] and altered E/I balance [14], leading to behavioral abnormalities such as social deficits [15,16], repetitive behaviors [17,18], and sensory alterations [19–21]. In the somatosensory cortex, Shank3 mutant mice display altered responses to whisker stimulation, which are attributed to increased excitability of Layer 2/3 pyramidal neurons and reduced inhibitory recruitment [22,23]. Reduced GABAergic inhibition, including dysfunction of parvalbumin interneurons, has been linked to sensory hyper-reactivity to weak stimuli in Shank3b mutant mice [19,22]. Despite this hyper-reactivity of cortical neurons, Shank3b mutant mice show behavioral hypo-reactivity when exposed to repetitive whisker stimulation. This hypo-reactivity is accompanied by reduced activation of immediate early gene c-fos in the primary somatosensory cortex (S1) and hippocampus, as well as decreased functional connectivity between these regions [21].

Most mechanistic studies have been performed in full knockout models, which often display severe phenotypes that may not fully reflect the genetic haploinsufficiency observed in PMS. In contrast, Shank3b heterozygous mice (Shank3b+/−), which more closely model human gene dosage conditions [17,24], remain less characterized in terms of large-scale sensory processing. Critically, the mechanisms underlying sensory adaptation in Shank3b+/− mice remain unclear, particularly at the mesoscale level where local circuit activity is integrated into distributed cortical dynamics. Recent studies in Shank3 mutant mice have demonstrated alterations in functional connectivity and their dependence on brain state, as well as disruptions of large-scale cortical dynamics associated with motor behavior [18,25]. These findings suggest that distributed, state-dependent cortical dynamics may represent an important substrate of dysfunction, but it remains unknown how sensory-evoked activity propagates across cortical networks in Shank3b+/− mice and whether this activation is altered during repeated stimulation. Furthermore, the contribution of brain state to these sensory-evoked dynamics has not been systematically investigated, despite its strong influence on cortical responsiveness and sensory integration [26]. As a result, it remains unclear whether sensory dysfunction in SHANK3 mutants originates from disruption of local circuit computations or large-scale, state-dependent cortical integration.

To address this, we combined whisker-dependent behavioral testing with wide-field calcium imaging of excitatory neurons in Shank3b+/− mice and their wild-type littermates (WT, Shank3b+/+). We assessed sensory discrimination using a texture Novel Object Recognition Test (tNORT) and characterized whisker-evoked responses over the entire dorsal cortex, adaptation during repeated stimulation, and large-scale propagation under awake and anesthetized conditions. Our results reveal that Shank3b+/− mice exhibit altered sensory discrimination and disrupted mesoscale cortical dynamics, with brain state critically modulating the nature and extent of these alterations in large-scale sensory integration.

## Materials and Methods

Littermate mice from the B6.129-Shank3tm2Gfng/J line were generated through Shank3b+/+ × Shank3b+/− matings. Separate cohorts were used for behavioral experiments (10 Shank3b+/+ mice: 5 females and 5 males; 30 Shank3b+/− mice: 17 females and 13 males), awake imaging (10 Shank3b+/+ mice: 4 females and 6 males; 13 Shank3b+/− mice: 6 females and 7 males), and imaging under anesthesia (5 Shank3b+/+ mice: 1 female and 4 males; 5 Shank3b+/− mice: 2 females and 3 males). Mice were housed under a 12-h light/dark cycle with ad libitum access to food and water. Investigators were blinded to genotype during data collection and analysis. All procedures complied with Italian Ministry of Health regulations (authorization no. 721/2020).

### Texture novel object recognition test

On postnatal day 21 (P21), 10 Shank3b+/+ and 30 Shank3b+/− mice of both sexes underwent a tNORT test adapted from Balasco et al. [21] (Fig. 1B). Based on established protocols [27], cube-shaped objects (∼ 4 × 4 cm) covered with fine-grit (120 G) or coarse-grit (60 G) sandpaper were placed in an open field arena and served as familiar and novel textures, respectively. Multiple identical replicas were used and rotated across sessions to minimize odor and object-identity confounds.

**Figure 1.**
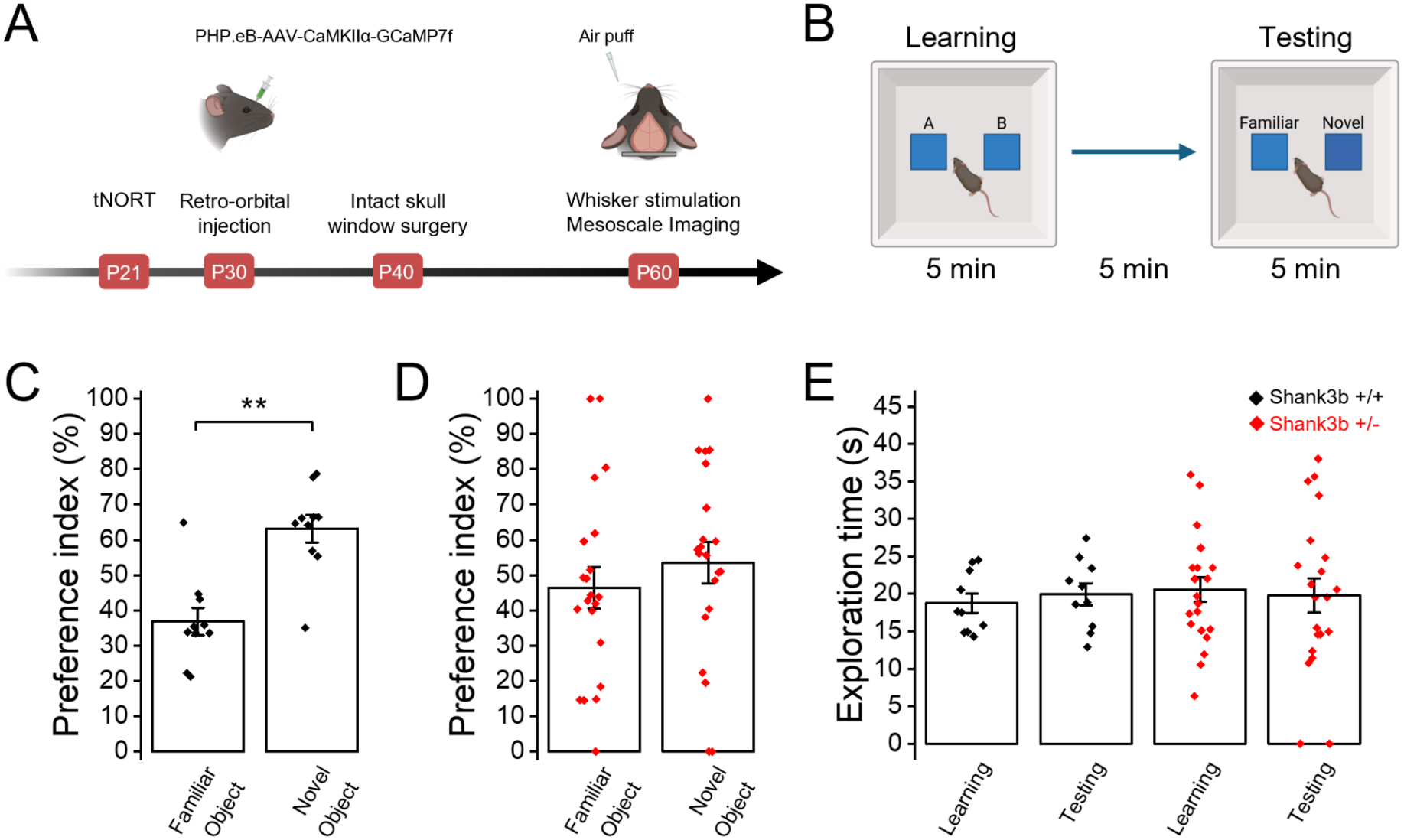
Timeline and whisker-dependent behavioral phenotype of Shank3b+/− mice. (A) Experimental timeline with texture novel object recognition test (tNORT), retro-orbital injection of GCaMP7f, optical window surgery and mesoscale imaging during whisker stimulation. P=postnatal day. (B) Representation of tNORT indicating learning and testing phase duration. Adapted from Balasco and colleagues [21]. (C-D) Quantification of absolute (dots) and average (bar) preference index for familiar (left) and novel (right) objects in Shank3b+/+ (C) and Shank3b+/− (D). Asterisks denote statistically significant differences. (E) Quantification of absolute (dots) and average (bar) exploration time during learning and testing phase in Shank3b+/+ (black) and Shank3b+/− (red).

During the 5-min learning phase, mice freely explored two identical 120 G objects positioned centrally and equidistant from each other and the arena walls. The brief exposure was intended to favor whisker-mediated exploration while limiting hippocampus-dependent memory contributions [28]. After a 5-min interval in a clean holding cage, mice underwent a 5-min testing phase with one familiar (120 G) and one novel (60 G) object. Object positions were counterbalanced and pseudorandomized across animals. Sessions were recorded at 30 fps using an overhead PointGrey FLIR Chameleon3 camera (CM3-U3-13Y3C-CS). The arena was cleaned with 70% ethanol between animals to remove olfactory cues.

### AAV injection and intact skull window surgery

To selectively express GCaMP7f in excitatory neurons, mice received a retro-orbital injection of ssAAV-PHP.eB/2-mCaMKIIα-jGCaMP7f-WPRE-bGHp(A) (1.3 × 10¹³ vg/mL; Viral Vector Facility, University of Zurich, Switzerland) at P30. The viral stock was diluted in sterile saline to a final volume of 150 µL, and animals were monitored during recovery.

Ten days later, mice underwent surgery for head-fixed imaging under isoflurane anesthesia (3% induction; 1–2% maintenance) in a stereotaxic apparatus (KOPF model 1900). Ophthalmic lubricant (Lacrilube) was applied, and body temperature was maintained at 37°C using a feedback-controlled heating pad. After local application of 2% lidocaine, the scalp and periosteum were removed, and bregma and lambda were identified and marked. A custom-made aluminum bar was attached posterior to lambda, and the exposed skull was sealed with dental cement (Super Bond C&B, Sun Medical). Animals were monitored until full recovery and then returned to standard housing with ad libitum access to food and water.

### Wide-field microscope

Wide-field calcium imaging was carried out using a custom epifluorescence microscope as previously described [29]. GCaMP7f was excited with a 470-nm LED (M470L3; Thorlabs) through a 482/18-nm bandpass filter (Semrock) and a dichroic mirror (DC FF 495-DI02 Semrock), then directed onto the cortex through a 2× Super Apochromatic objective (TL2X-SAP, 0.1 NA, 56.3-mm working distance; Thorlabs). Intrinsic reflectance was measured using a 530-nm LED (M530L4; Thorlabs) positioned at 45°. Fluorescence excitation and reflectance illumination were alternated stroboscopically at 20 Hz per LED. Both signals passed through a 525/50-nm bandpass filter (Semrock) and were recorded using an ORCA-Flash4.0 V3 CMOS camera (C13440-20CU; Hamamatsu) at 40 Hz. Images were acquired at 512 × 512 pixels, covering an approximately 11.5 × 11.5-mm field of view (FOV).

### Awake and anesthesia imaging

At P60, mice of both sexes were subjected to sensory stimulation consisting of single air puffs delivered to the left whiskers (N Shank3b+/+ = 10; N Shank3b+/− = 13). Imaging sequences were aligned across animals using a reference cross centered on bregma, with bregma and lambda serving as anatomical landmarks.

To assess sensory-evoked cortical dynamics under different brain states, a separate batch of animals (N Shank3b+/+ = 5; N Shank3b+/− = 5) was imaged awake and again under isoflurane anesthesia the following day. Anesthesia was induced at 5% and maintained at approximately 1.5% during imaging. Body temperature was maintained at 37°C using a feedback-controlled heating pad, and respiration was monitored.

### Unilateral multi-whisker stimulation

Air-puff stimulation was delivered using the Picospritzer III (General Valve™) connected to a tubing system positioned approximately 2 cm from the vibrissae. Individual trials had a total duration of 26 s and were organized into three phases: a 15 s pre-stimulus period, delivery of the air puff within a 1 s stimulation window, and a subsequent 10 s post-stimulus period. Each puff lasted 60 ms. For each imaging session in the awake condition, 40 consecutive stimulation trials were acquired per animal. Under anesthesia, 16 to 33 stimulation trials were acquired across mice.

### Data Analysis

Data were analyzed using MATLAB (MathWorks), ImageJ, and Origin.

#### Texture novel object recognition test

Exploration was defined as orienting the snout toward an object at a distance <2 cm or making direct nose contact. Behaviors such as grooming, digging, resting beside the object, or sitting on it were not considered exploratory. During the learning phase, object preference was calculated as:

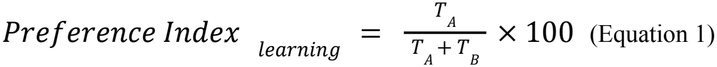

where *T_A_* and *T_B_* represent the exploration time of object A and object B, respectively.

During the testing phase, novelty preference was calculated as:

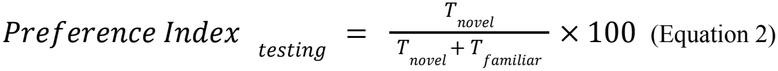

#### Imaging preprocessing

Fluorescence signals were expressed as ΔF/F₀ with the baseline fluorescence (F₀) defined as the mean signal preceding the whisker stimulation. Hemodynamic correction was subsequently applied as previously described [30] according to the following equation:

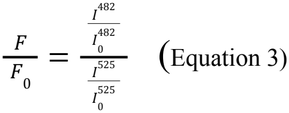

The corrected GCaMP signal (F/F₀) was derived using the ratio between the fluorescence signal at 482 nm (I₄₈₂) and the reflectance signal at 525 nm (I₅₂₅) [31,32]. Then, images were resized to 256 × 256 pixels.

#### Activated area

For each trial, the three frames showing the highest activity were averaged to generate an activity map. Activated areas were quantified from binarized masks using thresholds of mean + 2 SD for awake recordings and mean + 1 SD for anesthesia recordings.

#### Peak amplitude, Full width at half maximum and Area under the curve

Responses were averaged within each animal, and 10 × 10-pixel regions of interest (ROIs) were selected based on anatomical coordinates from the Allen Brain Mouse Atlas (https://mouse.brain-map.org/static/atlas). Peak amplitude (maximum signal within 1 s after stimulation), full width at half maximum (FWHM; response duration at 50% of peak amplitude), and area under the curve (AUC; temporal integral within the response window) were quantified.

#### Sensory response across trials

To assess response stability over time, sensory-evoked recordings from the SSp-bfd were divided into 8 consecutive groups of 5 stimuli each in the awake condition and 4 consecutive groups of 4 stimuli each under anesthesia. Peak amplitude, FWHM, and AUC were calculated for each group.

#### Wave propagation analysis

Wave propagation was analyzed in both hemispheres by converting masked activity into raster plots, identifying propagation events, and projecting their temporal order onto the two-dimensional FOV (Fig. 4A,B; Supplementary Fig. 3A). Five indicators were used to characterize propagation dynamics [33].

##### Data processing and event identification

Propagation analysis followed Cecchini and colleagues [34], with parameters adapted to the present datasets. Spatial smoothing and downsampling (factor 7) resulted in matrices of 14 x 26 pixels. For each pixel calcium traces were sampled with a time step of 50 ms, converted to zero mean and unit standard deviation, detrended via subtraction of a moving average of order 20 and upsampled by a factor 40. Spike times were defined as upwards crossings of the data-adaptive threshold T = mean (x) + std(x) with a minimum inter-event interval of 90 ms.

To identify propagation events, we used the SPIKE-Order approach [35] (for details please refer to Appendix S2 of [34]). After discarding all spikes that were not within 0.1 seconds of a mean calcium event, we applied adaptive coincidence detection [36] to match each spike to at most one spike in every other train. Spikes with a SPIKE-Synchronization value [37] below 0.33 were ignored.

To each of these events, we applied the asymmetric SPIKE-Order [35] which ranks the spikes in each event from first leader to last follower. We discarded split events and eliminated outlier spikes by using a maximum distance between consecutive spikes of 0.0225 seconds. The remaining well-defined events were then projected onto the 2D-field of view (see Fig. 4A,B).

##### Propagation Indicators

Five indicators quantified complementary properties of each propagation event.

Completeness: Number of participating pixels divided by the overall numbers of pixels in the FOV.

Clustering: Total number of participating neighbors (including diagonals) divided by total number of neighbors, both summed over all participating pixels. The higher the value, the more spatially concentrated the event.

(Spatial) Correlation: 1 - average difference between all pairs of neighbouring SPIKE-order values. High values indicate that spikes in a region are temporally very close to each other, i.e., that the activation visits different brain regions one at a time.

Amplitude and Angle: For each pair of pixels, we construct a vector which points from the earlier pixel (higher SPIKE-order value) towards the later pixel (lower SPIKE-order value) and has a length of half their SPIKE-order-difference. The amplitude is defined as the resultant length of the weighted average of all these vectors. Following [38], a renormalization is performed to account for different event sizes. Larger amplitudes reflect more pronounced preferred directions of propagation. The angle indicates the preferred direction.

For each animal and propagation indicator, stimulus-induced change was calculated as the percentage change between the mean post-stimulus and baseline values:

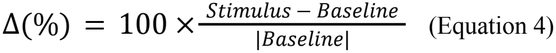

Analyses were performed on all detected events and repeated after excluding events with completeness below 0.45 or clustering below 0.75. The combined filters retained 3,001 events across genotypes (Supplementary Fig.3). For propagation angles, circular means were calculated for each trial and then averaged at the animal level. Angular displacement was defined as the signed shortest circular difference between post-stimulus and baseline angles.

### Statistical analysis

Within each genotype, familiar- and novel-object preference indices were compared using paired t-tests. Genotype comparisons of peak amplitude, FWHM, AUC, and propagation indices used two-sample t-tests. Response adaptation was analyzed using two-way repeated-measures ANOVA, with genotype and stimulus group as factors. Propagation indices were analyzed using linear mixed-effects models with genotype, brain state, hemisphere and their interaction as fixed effects and animal identity as a random intercept; p values were corrected for multiple comparisons using the false discovery rate (FDR). Genotype differences in angular displacement were assessed using an exact permutation test. Data are presented as mean ± standard error of the mean (SEM); statistical significance was set at p < 0.05 (*p < 0.05, **p < 0.01, ***p < 0.001).

## Results

To study how Shank3 haploinsufficiency affects sensory processing, we combined whisker-dependent tactile discrimination testing with wide-field calcium imaging characterizing cortical responses, adaptation to repeated stimulation, and sensory activity propagation under awake and anesthetized conditions (Fig. 1A).

### Shank3-mutant mice show altered whisker-dependent discrimination

We investigated tactile discrimination deficits in Shank3 mutant mice by screening Shank3b+/− and wild-type littermates using the tNORT test [21,27] (Fig. 1B, see Methods). During the testing phase, WT mice displayed a significant preference for the novel object (Fig. 1C; Familiar = 36.8 ± 7.07 %; Novel = 63.1 ± 7.07 %, N = 10; **p = 0.008, paired t-test), whereas Shank3b+/− mice failed to show any discrimination between familiar and novel objects (Fig. 1D; Familiar = 45.1 ± 4.01 %; Novel = 54.8 ± 4.01 %, N = 30; p = 0.29, paired t-test). Total exploration time in the open field did not differ between genotypes during the learning or testing phases (Fig. 1E; Shank3b+/+ Learning = 18.7 ± 1.27 s, Shank3b+/+ Testing = 19.9 ± 1.47 s, N = 10; Shank3b+/− Learning = 19.6 ± 1.23 s, Shank3b+/− Testing = 17.4 ± 1.78 s, N = 30). These findings demonstrate a selective impairment in whisker-dependent novel object discrimination in Shank3b+/− mice.

### Reduced whisker-evoked cortical responses and temporal adaptation in awake Shank3-mutant mice

We tested the cortical responses evoked by unilateral multi-whisker stimulation in awake head-fixed mice of both genotypes. All mice showed a clear cortical activation, primarily localized in the contralateral barrel field (SSp-bfd_R_) and extending to secondary motor regions (MOs, Fig. 2A). The activated area was significantly smaller in Shank3b+/− mice compared to their WT littermates (Fig. 2B; Shank3b+/+ = 0.43 ± 0.04 mm², N = 10; Shank3b+/− = 0.31 ± 0.01 mm², N = 13; **p = 0.004, two-sample t-test). This result suggests that the sensory-evoked response of the cortex is weakened and more localized in Shank3b+/− mice.

**Figure 2.**
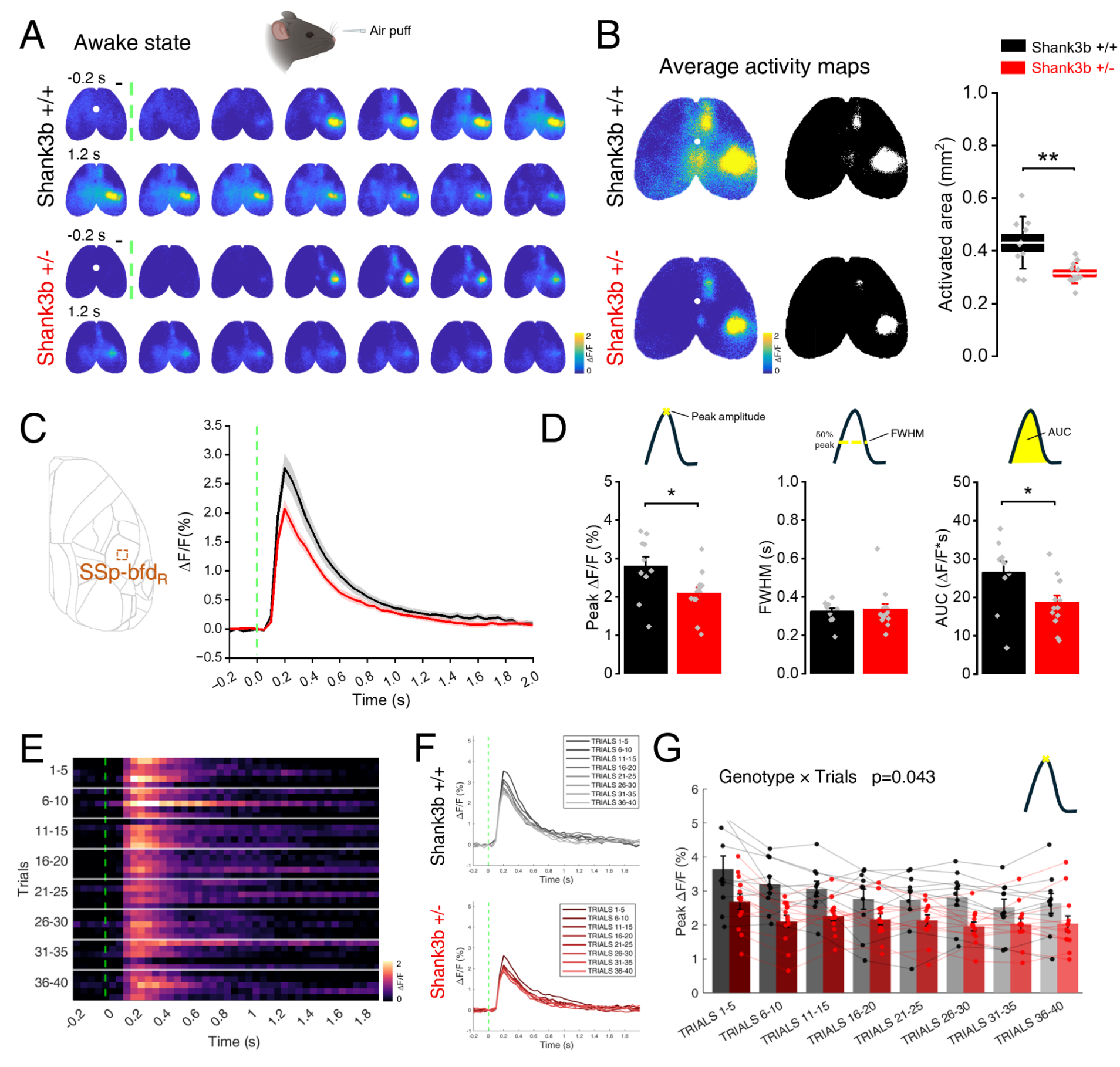
Altered sensory-evoked response and temporal adaptation in Shank3b+/− awake mice. (A) Representative activation sequence of sensory-evoked response to whisker stimulation in Shank3b+/+ (top, black) and Shank3b+/− (bottom, red). Green dashed line represents the whisker stimulus time point. White dot represents bregma, scale bar: 2 mm. (B) (Left) Representative image of the average activity maps with their relative binarized masks in Shank3b+/+ (top) and Shank3b+/− (bottom). White dot represents bregma. (Right) Quantification of absolute (dots) and average (line) activated area in Shank3b+/+ (black) and Shank3b+/− (red). Asterisk denotes statistically significant differences. (C) Sensory-evoked activity of the contralateral barrelfield cortex (inset) in Shank3b+/+ (black) and Shank3b+/− (red). Green dashed line represents the whisker stimulus time point. Shaded areas represent SEM. (D) Quantification of absolute (dots) and average (bar) peak amplitude (left), Full Width at Half Maximum (middle) and Area Under the Curve (Right) in Shank3b+/+ (black) and Shank3b+/− (red). Asterisks denote statistically significant differences. (E) Representative example of single-trial activation of the SSp-bfd_R_ following whisker stimulation in one mouse. The green dashed line indicates the whisker stimulus time point. (F) Sensory-evoked activity of the SSp-bfd_R_ clustering different trials in Shank3b+/+ (top) and Shank3b+/− (bottom). Green dashed lines represent the whisker stimulus time point. (G) Quantification of absolute (dots) and average (bar) peak amplitudes for each set of trials in Shank3b+/+ (black) and Shank3b+/− (red) mice.

To identify which cortical regions contributed to this difference, the dorsal cortex was subdivided into functional areas (see Methods). Although not statistically significant, several regions in the stimulated hemisphere showed a tendency toward reduced activation in Shank3b+/− mice, including MOs-a, PPC, and VIS-a of the stimulated hemisphere (Supplementary Fig.1A).

In the SSp-bfd, the peak amplitude of the sensory-evoked response was significantly reduced in Shank3b+/− mice, whereas the FWHM did not differ between genotypes (Fig. 2C and D; Peak amplitude: Shank3b+/+ = 2.8 ± 0.2 %, N = 10; Shank3b+/− = 2.08 ± 0.1 %, N = 13; *p = 0.02, two-sample t-test; FWHM: Shank3b+/+ = 0.32 ± 0.02 s, N = 10; Shank3b+/− = 0.33 ± 0.02 s, N = 13). Consistent with this reduction, the AUC was also significantly decreased in Shank3b+/− mice (Fig. 2D; Shank3b+/+ = 26.4 ± 2.88 %·s, N = 10; Shank3b+/− = 18.6 ± 1.80 %·s, N = 13; *p = 0.02, two-sample t-test).

Together, these findings indicate that reduced sensory-evoked cortical activity in Shank3b+/− mice is largely driven by diminished responses in the SSp-bfd.

Adaptation to repeated sensory stimuli is also impaired in patients with PMS [2]. To investigate whether this mechanism was disrupted in Shank3-mutant mice, we analyzed the cortical response to repeated presentations of the same sensory stimulus. Trials were grouped into eight sets of 5 repetitions of air-puff stimulation to assess how the two genotypes adapt SSp-bfd activity following repeated stimulus presentation (Fig. 2E and F). Analysis of peak amplitudes revealed significant effects of Genotype and Trials, as well as a significant Genotype × Trials interaction (two-way RM ANOVA; N Shank3b+/+ = 10, N Shank3b+/− = 13; see Supplementary Table 1), suggesting a different adaptation between genotypes. Specifically, WT mice exhibited progressive adaptation, with SSp-bfd activity gradually decreasing while Shank3b+/− mice showed a mostly flat SSp-bfd activity across trials, indicating genotype-dependent alterations in the temporal dynamics of the sensory response (Fig. 2G). No significant differences were observed when comparing both AUC and FWHM between consecutive sets of trials (Supplementary Fig.2A and B).

Together, these findings indicate that the two genotypes exhibit distinct temporal response dynamics, with Shank3b+/− mice displaying no reduction in response amplitude across repeated stimulation.

### Stimulus-evoked response of the ipsilateral hemisphere is increased in Shank3-mutant mice under anesthesia

We next investigated whether brain state influences sensory-evoked response deficits in Shank3b haploinsufficient mice. Under anesthesia, the response extended beyond the SSp-bfd_R_, recruiting the ipsilateral barrelfield cortex (SSp-bfd_L_) and a large portion of both hemispheres (Fig. 3A, Supplementary Fig.1B). Although the activated cortical area was larger in Shank3b+/− mice than in WT littermates, this difference did not reach statistical significance (Fig. 3B; Shank3b+/+ = 1.7 ± 0.1 mm², Shank3b+/− = 2.1 ± 0.2 mm²; p = 0.2, two-sample t-test, N = 5 per genotype).

**Figure 3.**
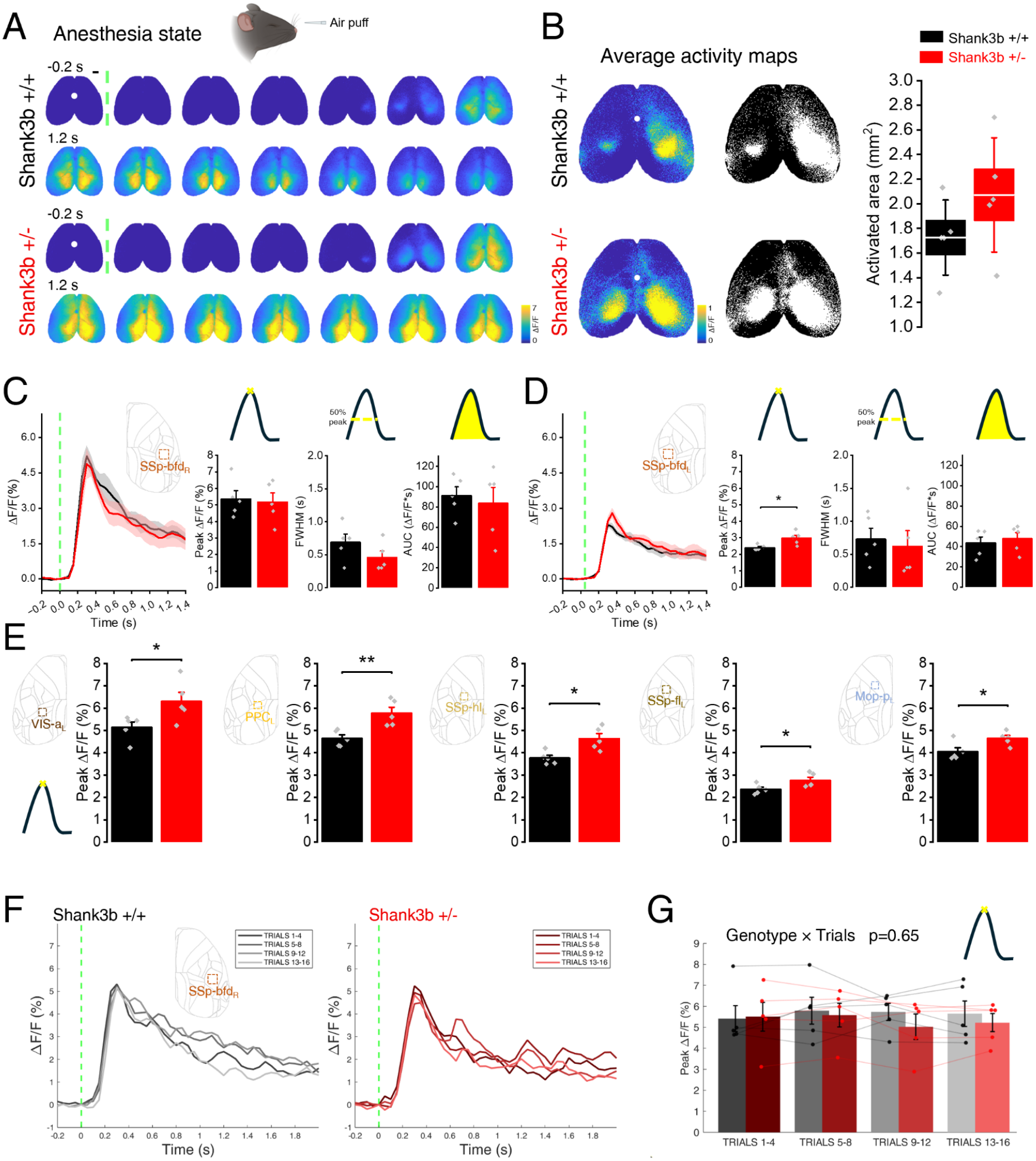
The ipsilateral hemisphere shows higher sensory-evoked response in Shank3b+/− anesthetized mice. (A) Representative activation sequence of sensory-evoked response to whiskers stimulation in Shank3b+/+ (top, black) and Shank3b+/− (bottom, red). Green dashed line represents the whisker stimulus time point. White dot represents bregma, scale bar: 2 mm. (B) (Left) Representative image of the average activity maps with their relative binarized masks in Shank3b+/+ (top) and Shank3b+/− (bottom). White dot represents bregma. (Right) Quantification of absolute (dots) and average (line) activated area in Shank3b+/+ (black) and Shank3b+/− (red). Asterisk denotes statistically significant differences. (C-D) Sensory-evoked activity of contralateral (C, SSp-bfd_R_) and ipsilateral (D, SSp-bfd_L_) barrelfield with the relative quantification of absolute (dots) and average (bar) peak amplitude (left), Full Width at Half Maximum (middle) and Area Under the Curve (Right) in Shank3b+/+ (black) and Shank3b+/− (red). Green dashed line represents the whisker stimulus time point. Shaded areas represent SEM. Asterisks denote statistically significant differences. (E) Quantification of absolute (dots) and average (bar) peak amplitude for different cortical areas of the ipsilateral hemisphere (VIS-a_L_, PPC_L_, SSp-hl_L_, SSp-fl_L_, MOp-p_L_) in Shank3b+/+ (black) and Shank3b+/− (red). Asterisks denote statistically significant differences. (F) Sensory-evoked activity of the SSp-bfd_R_ (inset) clustering different trials in Shank3b+/+ (top) and Shank3b+/− (bottom). Green dashed lines represent the whisker stimulus time point. (G) Quantification of absolute (dots) and average (bar) peak amplitude for each set of trials in Shank3b+/+ (black) and Shank3b+/− (red) mice.

No significant genotype differences were detected in the SSp-bfd_R_ (Fig. 3C; Peak amplitude: Shank3b+/+ = 5.4 ± 0.5 %, Shank3b+/− = 5.2 ± 0.5 %; FWHM: Shank3b+/+ = 0.69 ± 0.12 s, Shank3b+/− = 0.46 ± 0.09 s; AUC: Shank3b+/+ = 91.1 ± 8.63 s, Shank3b+/− = 83.7 ± 15.6 s, two-sample t-test, N = 5 per genotype). However, Shank3b+/− mice showed significantly higher peak amplitudes than WT littermates in several ipsilateral sensory areas (SSp-bfd_L_: Shank3b+/+ = 2.40 ± 0.07 %, Shank3b+/− = 2.98 ± 0.17 %, *p = 0.02; SSp-hl_L_: Shank3b+/+ = 4.0 ± 0.2 %, Shank3b+/− = 4.6 ± 0.1 %, *p = 0.03; SSp-fl_L_: Shank3b+/+ = 2.4 ± 0.09 %, Shank3b+/− = 2.8 ± 0.13 %, *p = 0.04; VISa_L_: Shank3b+/+ = 5.1 ± 0.2 %, Shank3b+/− = 6.3 ± 0.4 %, *p = 0.04, two-sample t-test, N = 5 per genotype), the associative posterior parietal cortex (PPC_L_: Shank3b+/+ = 4.6 ± 0.1 %, Shank3b+/− = 5.8 ± 0.3 %, **p = 0.008, two-sample t-test, N = 5 per genotype) and primary motor cortex (MOp-p_L_: Shank3b+/+ = 3.8 ± 0.1 %, Shank3b+/− = 4.6 ± 0.2 %, *p = 0.01, two-sample t-test, N = 5 per genotype) (Fig. 3D and E, Supplementary Fig.1B). We next examined response adaptation across repeated stimuli in the SSp-bfd_R_ (Fig. 3F). No significant Genotype × Trial interaction was found for peak amplitude, FWHM or AUC (Fig. 3G, Supplementary Fig.2C and D and Supplementary Table 2). Thus, the genotype-dependent difference in response adaptation observed in awake mice was not detected under anesthesia.

Together, these findings indicate that Shank3b haploinsufficiency is associated with brain-state-dependent alterations in sensory-evoked cortical responses, including enhanced recruitment of ipsilateral cortical regions under anesthesia.

### Propagation of sensory-evoked cortical activity is less complete in Shank3-mutant mice during wakefulness

We next examined whether the propagation of the sensory-evoked response differed between genotypes and brain states. Propagation events were extracted during a 2-s window a second before (baseline) and right after (post-stimulus) whisker stimulation in the same mice between awake and anesthesia states (Supplementary Fig.3A). Five complementary indicators characterized different properties of propagation (Fig. 4A and B and Supplementary Fig.3C; see Methods). For each indicator, stimulus-induced modulation was expressed as the percentage change from baseline to the mean post-stimulus value. Based on the cortical response patterns in Figs. 2 and 3, we focused primarily on the contralateral hemisphere during wakefulness and the ipsilateral hemisphere under anesthesia, while also testing the effects of genotype, brain state, and hemisphere.

**Figure 4.**
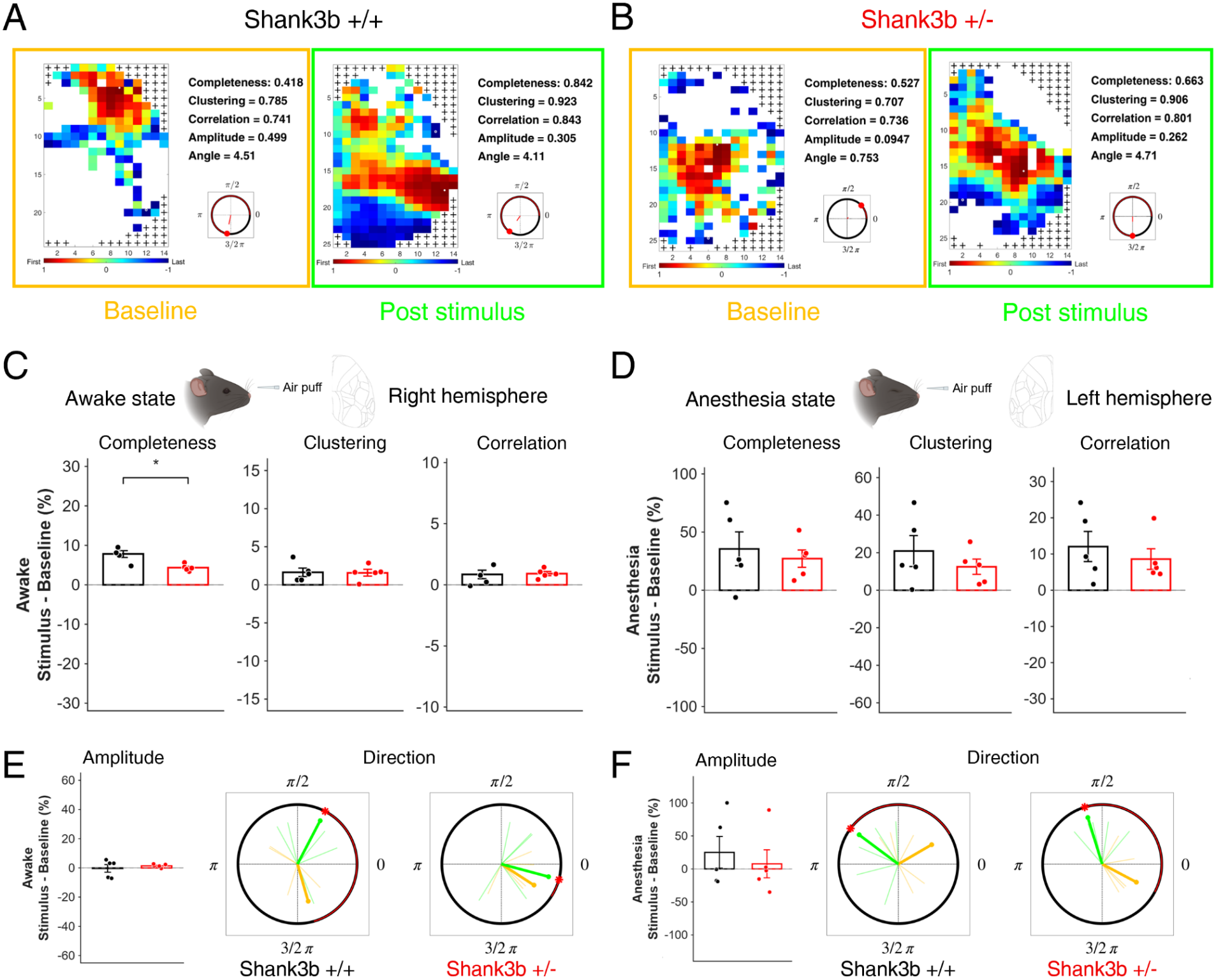
The aberrant sensory-evoked propagation in Shank3b+/− mice is more prominent in the awake brain-state. (A-B) Representative events, together with their corresponding propagation indices in the baseline (yellow) and post-stimulus (green) periods for Shank3b+/+ (A, black) and Shank3b+/− (B, red) mice. (C-D) Quantification of absolute (dots) and average (bar) of the stimulus-induced percentage change relative to baseline for Shank3b+/+ (black) and Shank3b+/− (red) in the awake (C) and anesthesia (D) brain state for each propagation index. Asterisks denote significance. (E-F) Quantification of absolute (dots) and average (bar) of the stimulus-induced percentage change relative to baseline for Shank3b+/+ (black) and Shank3b+/− (red) for propagation amplitude with circular plot showing the average propagation angle during post-stimulus (green) and baseline (yellow) in the awake state (E) and under anesthesia (F).

During wakefulness, whisker stimulation increased completeness relative to baseline, but this increase was significantly smaller in Shank3b+/− mice than in WT littermates (Fig. 4C) (Shank3b+/+ = 7.8 ± 0.8%, Shank3b+/− = 4.3 ± 0.4%; *p = 0.01, two-sample t-test, N = 5 per genotype). No significant differences were observed between genotypes for the other indicators (Fig. 4C) and in the ipsilateral hemisphere (Supplementary Fig.4A and C). This result suggests that the stimulus-induced events in Shank3b+/− mice are disrupted in terms of their completeness across the contralateral hemisphere in the awake state. Filtering less ‘clean’ events based on their completeness and clustering (Supplementary Fig.3B-D, see Methods), we found that for the more complete and less fragmented events Shank3b+/− mice again showed a significantly smaller stimulus-induced increase in completeness compared with Shank3b+/+ mice (Shank3b+/+ = 7.2 ± 0.5 %, Shank3b+/− = 2.6 ± 0.9 %; **p = 0.003, two-sample t-test, N = 5 per genotype) (Supplementary Fig.3E). Under anesthesia, no significant genotype differences were observed in both hemispheres (Fig. 4D and F; Supplementary Fig.4B and D), although brain state emerged as the main factor associated with propagation dynamics, with significant state effects on completeness, clustering and correlation (Linear mixed effect with FDR correction, Supplementary Table 3). In contrast, genotype and hemisphere did not significantly affect any of the propagation metrics. Genotype × brain state × hemisphere interactions were not significant for any metric, indicating that the effect of brain state on propagation was broadly similar in both hemispheres between WT and Shank3b+/− mice (Supplementary Table 3).

Finally, we examined stimulus-related changes in propagation direction. During wakefulness, the mean angular shift was +59.1° in WT mice and +23.4° in HET mice (Fig. 4E). Under anesthesia, the corresponding shifts were +81.9° and +38.1°, respectively (Fig. 4F). No significant genotype-dependent differences in angular displacement were detected.

Together, these results indicate that Shank3b+/− mice exhibit an altered stimulus-induced propagation response during wakefulness in the stimulated hemisphere, characterized particularly by reduced stimulus-evoked completeness of the events. This genotype-dependent alteration was brain-state dependent, as the modulation of propagation during wakefulness was largely absent under anesthesia.

## Discussion

Here, we combined tactile discrimination testing with wide-field calcium imaging to investigate sensory processing in Shank3b+/− mice across behavioral, local and large-scale network levels. Mutant mice showed impaired texture discrimination and weaker contralateral SSp-bfd responses during wakefulness. Under anesthesia, these differences were no longer detected, whereas peak responses were enhanced in selected ipsilateral regions. Sensory-evoked propagation was also altered during wakefulness.

The failure of Shank3b+/− mice to discriminate familiar from novel textures was not accompanied by any difference in total exploration time, arguing against a general reduction in exploratory drive or a gross motor confound (Fig. 1C-E). This is consistent with previous reports of texture- and touch-related deficits in Shank3 models [19,21,27] and extends them to the heterozygous genotype, which better approximates the gene dosage of PMS than full knockouts. Both the activated area and the amplitude of the SSp-bfd response were reduced in Shank3b+/− mice (Fig. 2A-D), at first sight contrasting with the cortical hyperexcitability described in Shank3B knockout mice [22,23]. Differences in gene dosage (full knockout vs heterozygous Shank3b mice), animal age (4-6 instead of 2 months old), stimulation modality (single vs multi-whisker) and imaging target (single L2/3 neurons vs averages over entire cortical columns) may help explain this discrepancy. Moreover, wide-field imaging of CaMKIIα-expressing neurons captures population activity integrated across layers but cannot distinguish whether reduced signals reflect weaker feed-forward drive, stronger local inhibition, or altered pyramidal-cell recruitment. The deficit was largely confined to SSp-bfd, as other regions showed only non-significant trends, suggesting a prominent alteration in local sensory encoding with possible consequences for distributed processing.

Adaptation to repeated stimulation was also altered (Fig. 2E-G): peak amplitude progressively decreased in WT mice but remained relatively stable in mutants. This profile is compatible with enhanced short-term depression of thalamocortical or intracortical synapses [6,39], altered recruitment of local inhibition [7,22], or slower recovery of the response between trials [39]. We speculate that this altered adaptation may reduce the ability to signal changes in sensory input and contribute to impaired texture discrimination.

Under isoflurane anesthesia, contralateral SSp-bfd responses no longer differed between genotypes, whereas several ipsilateral sensory, associative, and motor areas showed higher peak amplitudes in Shank3b+/− mice. This reduced lateralization of the response might reflect a loss of spatial differentiation in the mutant mice under anesthesia. The spread of the evoked activity in the ipsilateral hemisphere could reflect a reduced interhemispheric inhibition that is unmasked only under anesthesia, consistent with the weak interneuron gating reported in Shank3 models [22].

We next examined whether local sensory deficits were accompanied by altered cortical propagation (Fig. 4). During wakefulness, whisker stimulation increased propagation completeness in WT mice, indicating that more extensive cortical events were triggered by the stimulation compared to the spontaneous activity. This stimulus-induced activation was smaller in Shank3b+/− mice. This suggests that different spatiotemporal patterns are recruited after stimulation between genotypes, consistent with reports of altered motif expression in ASD models [25,40].

Together, our findings can be framed within the E/I imbalance described in Shank3 models [22], and with the awake cortical hyperconnectivity we previously reported in Shank3b+/− mice [18]. Excessive integration at the expense of functional differentiation may limit the ability of the cortex to generate a robust, spatially extended response to a sensory stimulus. In line with this, in awake mutants the evoked response was weaker in SSp-bfd (Fig. 2A-D), engaged a smaller cortical area (Fig. 2B), and exhibited less spatially complete propagation (Fig. 4C). We speculate that these alterations reflect a reduced evoked cortical complexity, with weaker local response and dampened cortical feedback and feedforward processing across the stimulated hemisphere. Such a system, which quickly settles into a low-responsive regime, may be less able to signal changes in the sensory input, providing a possible link with the impaired texture discrimination. Future evaluations of the perturbational complexity index of the sensory-evoked response (as in [26]) may provide further details on the hypothesized low-complexity, high-integration regime of Shank3 brains.

Anesthesia modified this picture. Isoflurane enhances synaptic and tonic GABA_A_-mediated inhibition and promotes slow, globally synchronized cortical activity [26], which may reduce the functional differences between genotypes, as we observed at the level of cortical connectivity [18]. Consistently, the deficits in the contralateral SSp-bfd and in propagation were no longer detectable (Fig. 3C, Fig. 4D), whereas the ipsilateral hemisphere showed stronger recruitment in the mutants (Fig. 3D,E). This interhemispheric redistribution may be accounted for by the attenuated inhibitory tone of the mutant cortex. In the presence of deficient interneuron-mediated inhibition, the globally synchronized activity induced by isoflurane is less effectively constrained and propagates more readily across the corpus callosum, resulting in enhanced recruitment of the ipsilateral hemisphere relative to wild-type. Although the lack of genotype differences under anesthesia was observed in a small cohort, these data suggest that brain state is a critical variable when assessing sensory processing alterations in Shank3 models.

Some limitations should be acknowledged. The propagation analysis was performed on a small cohort (N = 5 per genotype), and awake and anesthetized recordings were acquired in a fixed order on consecutive days, so the effects of brain state cannot be fully separated from repeated imaging. Wide-field imaging lacks cellular and laminar resolution and, using a CaMKIIα promoter, provides no information on inhibitory populations, which are central candidates for the phenotype. Finally, the correlational nature of our data does not allow us to establish causal links between reduced evoked responses, altered adaptation, and impaired discrimination.

Overall, our findings indicate that Shank3 haploinsufficiency impairs tactile discrimination and alters the spatiotemporal properties of cortical responses to whisker stimulation, affecting local response amplitude, adaptation to repeated stimulation and state-dependent mesoscale propagation. These results highlight the role of brain state in shaping sensory-evoked activity and provide a framework for understanding sensory processing deficits in ASD and PMS.

Future studies should test the causal relationships suggested by our data. Recent all-optical approaches, which combine imaging with optogenetic manipulation, now allow cortical activity to be measured and modulated simultaneously, with two-photon microscopy [41,42] and wide-field systems [43,44]. Applied to Shank3b+/− mice, these tools could be used to modulate SSp-bfd excitatory or inhibitory neurons, to test whether restoring the local response and its adaptation is sufficient to rescue tactile performance.

## Acknowledgements

This work has been funded by Telethon Seed Grants GSA22E006 and GSA25E002 (ALAM), Fondo di Beneficenza Intesa San Paolo, Liberalità Centrali 2021, grant number: B/2021/0202 (AM, ALAM), Fondazione Banca d’Italia, contributi liberali alla ricerca 2022 (AM, ALAM), Fondazione Ospedale Pediatrico Meyer (AM), Autism Research Institute, Research Grant 2023 (AM), European Union - NextGenerationEU - National Recovery and Resilience Plan, Mission 4 Component 2 - Investment 1.4 – Strengthening research facilities and creation of “Campioni Nazionali di R&S” on Key Enabling Technologies - National Center for Gene Therapy and Drugs based on RNA Technology - CN00000041 - CUP B13C22001010001 (AM), Italian Ministry of University and Research (MUR) – “Dipartimenti di Eccellenza 2023-2027” - 58514_DIPECC_23_27- to the Department NEUROFARBA. Authors thank Alessandro Scaglione, Giacomo Mazzamuto, Gloria Cecchini and Curzio Checcucci for technical support.

## Author Contributions (CRediT)

MA, EM and ALAM conceived the study.

MA, EM, TK and ALAM designed and interpreted experiments and computational analyses.

MA, EM and LC performed experiments and generated data.

MA, EM, TU and TK conducted computational analyses.

MA, TK and ALAM drafted the manuscript.

ALAM and AM contributed funding and resources.

## Data and Code Availability Statement

The datasets and code generated during this study are available from the corresponding author upon reasonable request.

## Declaration of generative AI and AI-assisted technologies in the manuscript preparation process

During the preparation of this work the authors used ChatGPT in order to improve the syntax and the readability of the manuscript. After using this tool/service, the authors reviewed and edited the content as needed and take full responsibility for the content of the published article.

## Supplementary Information

**Supplementary Figure 1.**
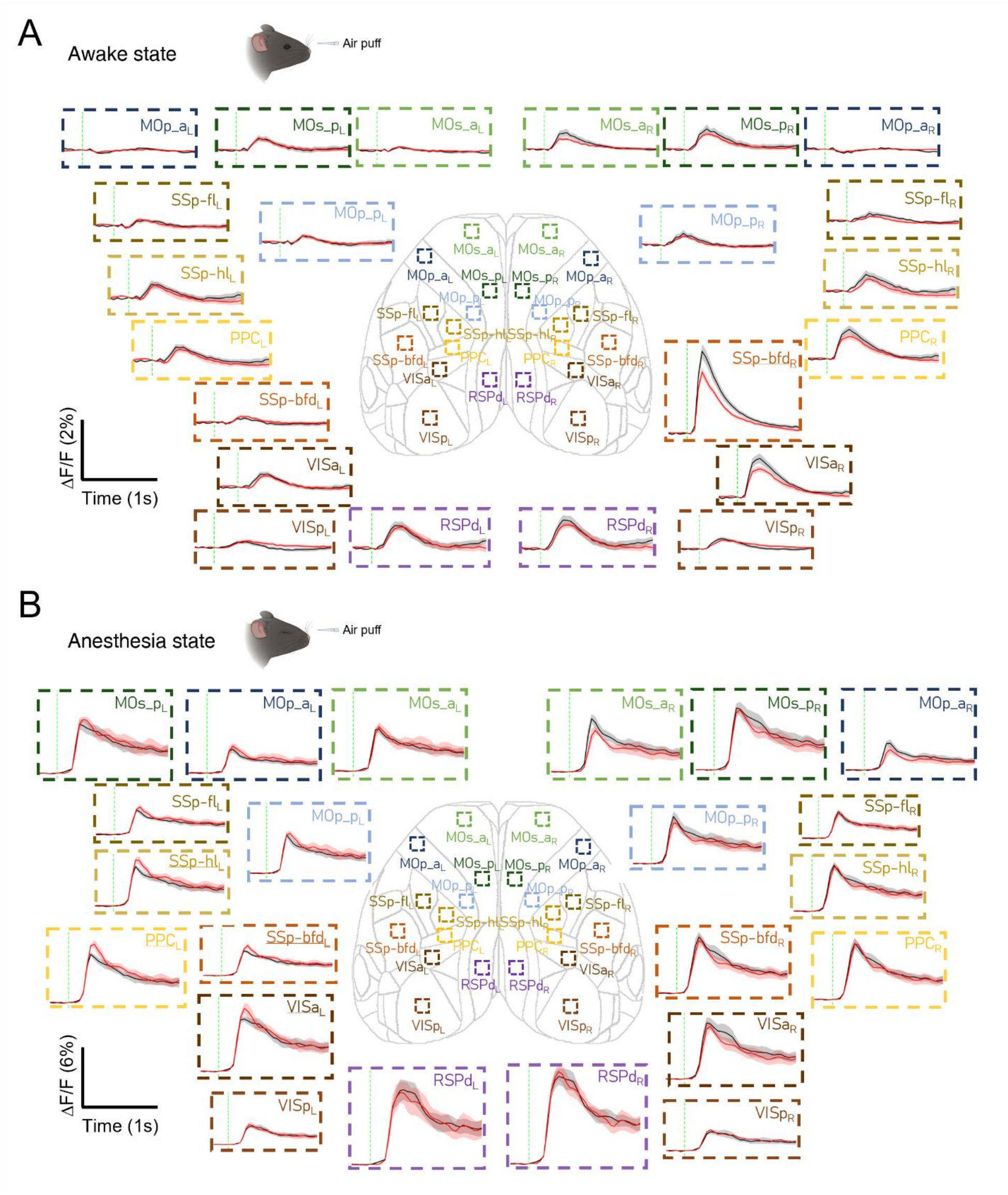
Parcellation and sensory-evoked response across different functional areas. (A-B) Cortical parcellation with the relative sensory-evoked activity in Shank3b+/+ (black) and Shank3b+/− (red) in the awake state (A) and under anesthesia (B). Green dashed lines represent the whisker stimulus time point. Shaded areas represent SEM. Areas with an underline show significant differences.

**Supplementary Figure 2.**
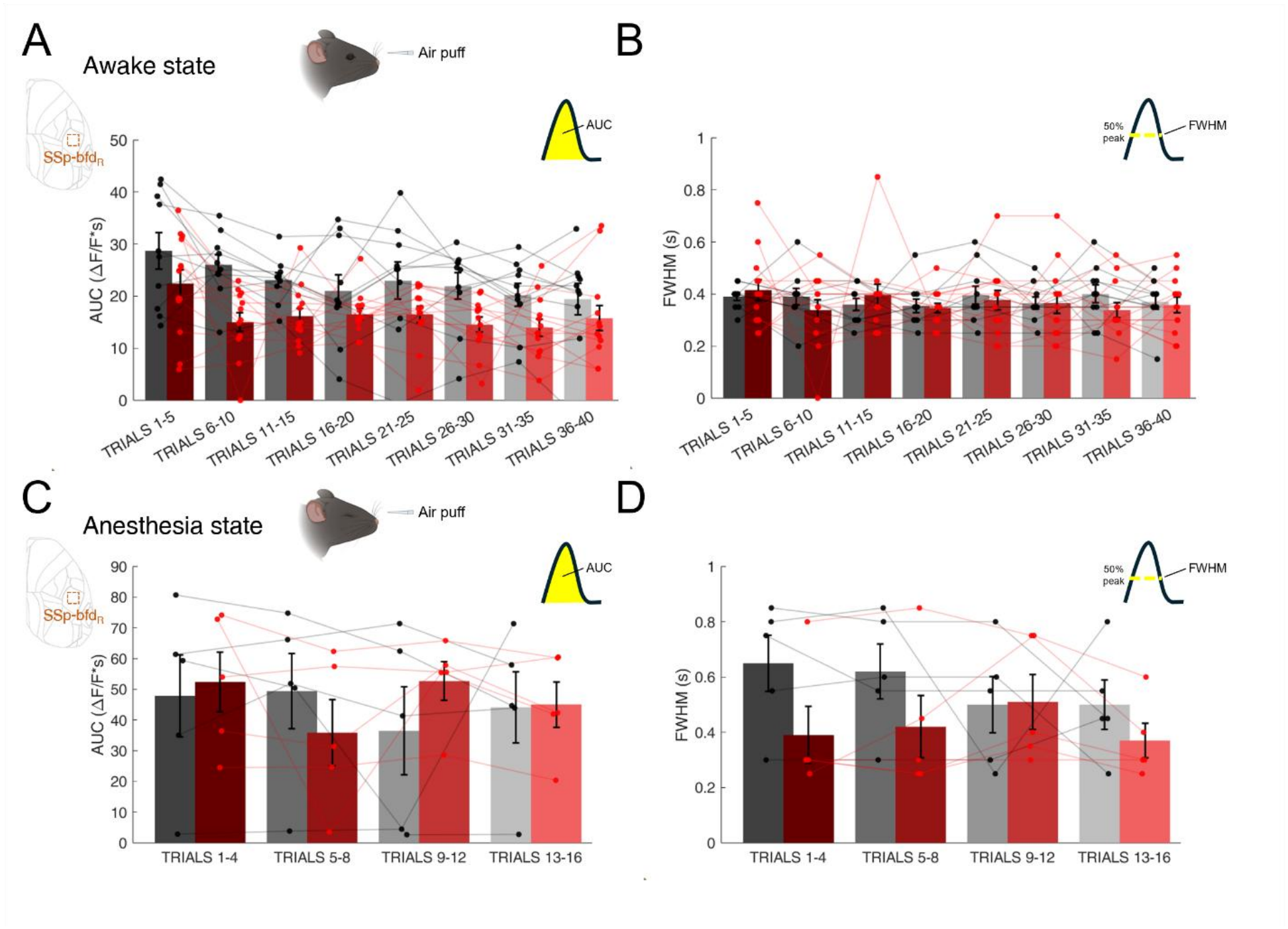
Peak amplitude, area under the curve and full width at half maximum across sets of trials. (A-B) Quantification of absolute (dots) and average (bar) AUC (A) and FWHM (B) of the contralateral SSp-bfd for each set of trials in Shank3b+/+ (black) and Shank3b+/− (red) in the awake state. (C-D) Quantification of absolute (dots) and average (bar) AUC (C) and FWHM (D) of the contralateral SSp-bfd for each set of trials in Shank3b+/+ (black) and Shank3b+/− (red) in the anesthesia state.

**Supplementary Figure 3.**
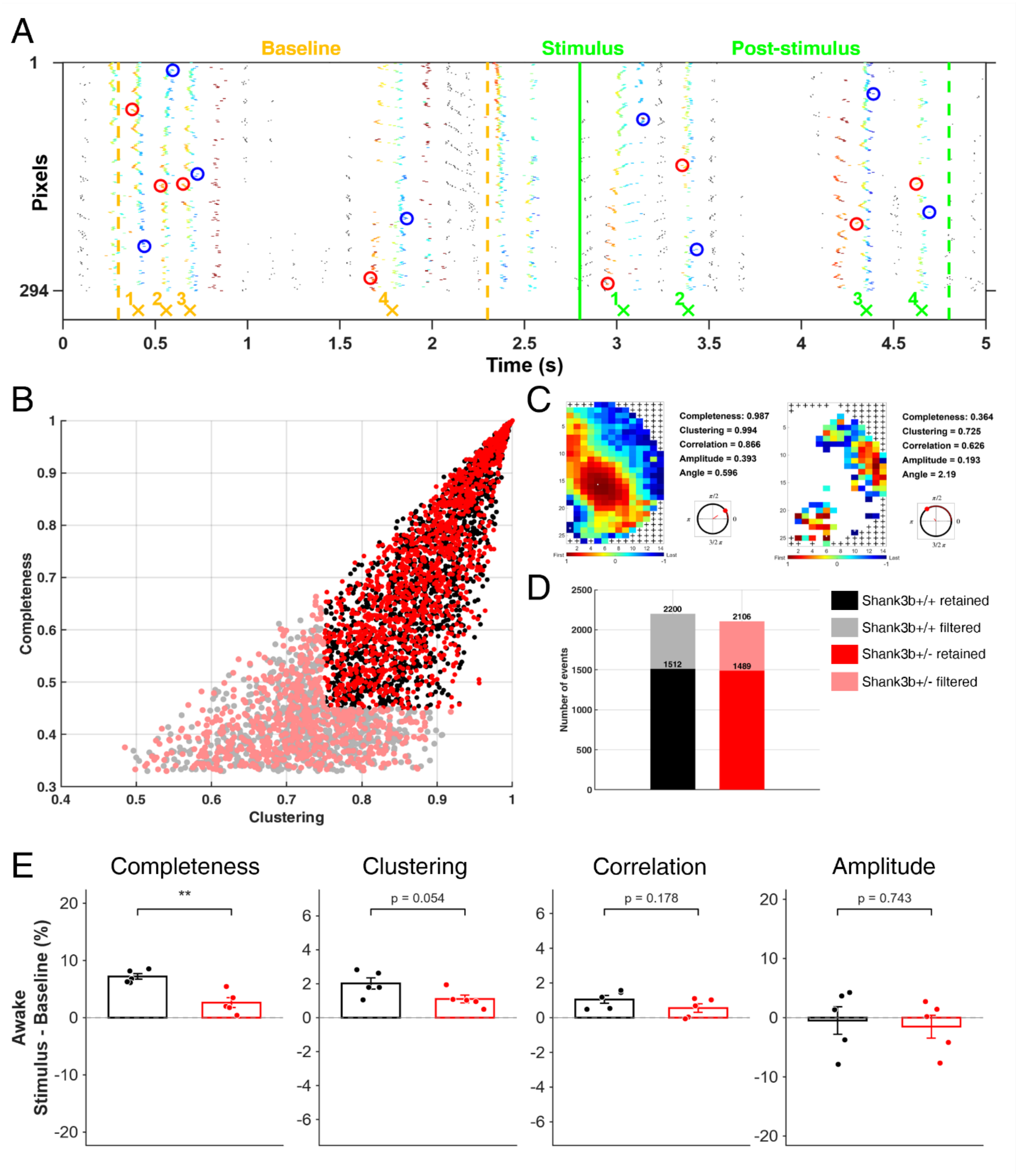
Propagation events and filtering. (A) Example of global events during the baseline and post-stimulus periods. The raster plot shows a set of 8 events, 4 before and 4 after the stimulus. The gradient color indicates the temporal propagation of each event, with the red circle marking the first activated pixel and the blue circle the last activated pixel. The green solid line indicates the stimulus time point, while the dashed yellow and green lines delimit the baseline and post-stimulus periods, respectively. (B) Distribution of completeness and clusterness for propagation events retained or filtered in Shank3b+/+ and Shank3b+/− mice. Each point represents an individual propagation event. Retained events are shown in black (Shank3b+/+) and dark red (Shank3b+/−), whereas filtered events are shown in gray (Shank3b+/+) and light red (Shank3b+/−). (C) Representative examples of individual propagation events with different completeness and clusterness values. The left panel illustrates an event with high completeness and clusterness (retained), whereas the right panel depicts an event with low completeness and clusterness (filtered). (D) Number of propagation events retained after filtering compared with the total number of detected events in Shank3b+/+ and Shank3b+/− mice. The light bars indicate the total number of detected events, whereas the dark bars indicate events retained after filtering. (E) Quantification of absolute (dots) and average (bar) of the stimulus-induced percentage change relative to baseline for Shank3b+/+ (black) and Shank3b+/− (red) in the awake state after filtering for each propagation index. Asterisks denote significance.

**Supplementary Figure 4.**
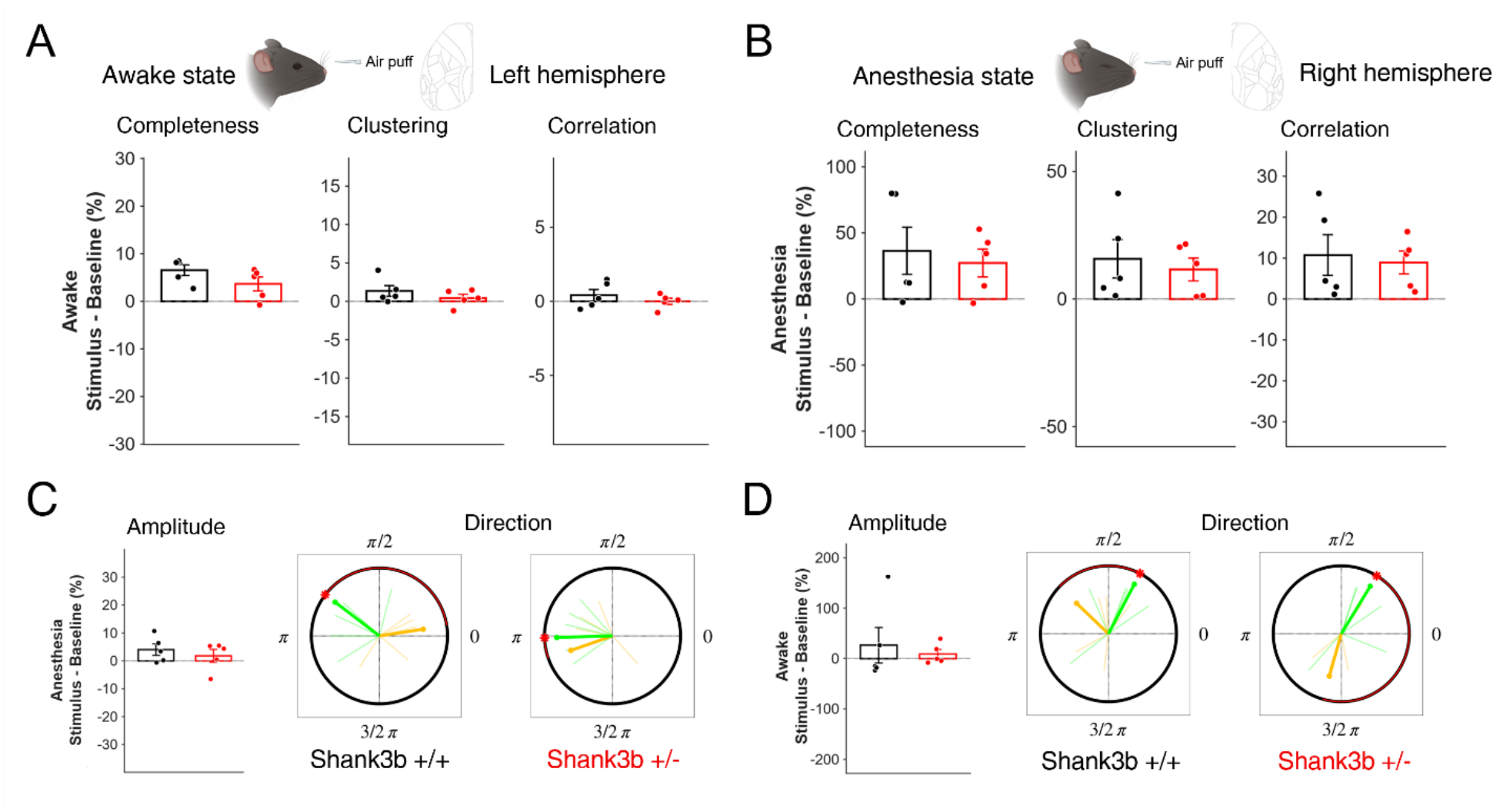
Propagation of the sensory-evoked response for the left hemisphere in the awake state and for the right hemisphere in the anesthesia state. (A-B) Quantification of absolute (dots) and average (bar) of the stimulus-induced percentage change relative to baseline for Shank3b+/+ (black) and Shank3b+/− (red) in the awake (A) and anesthesia (B) brain state for each propagation index. Asterisks denote significance. (C-D) Quantification of absolute (dots) and average (bar) of the stimulus-induced percentage change relative to baseline Shank3b+/+ (black) and Shank3b+/− (red) for propagation amplitude with circular plot showing the average propagation angle during post-stimulus (green) and baseline (yellow) in the awake state (C) and under anesthesia (D).

**Supplementary Table 1.** Two-way repeated-measures ANOVA for peak amplitudes across Genotype and Trials in the awake state. Trials correspond to stimulus sets (5 trials per set).

|  | **SumSq** | **DF** | **MeanSq** | **F** | **pValue** |
|---|---|---|---|---|---|
| **Genotype** | 25.558 | 1 | 25.558 | 6.83 | 0.016 |
| **Error** | 78.572 | 21 | 3.742 | // | // |
| **Trials** | 12.945 | 7 | 1.8493 | 16.008 | <0.001 |
| **Genotype × Trials** | 1.7267 | 7 | 0.24667 | 2.1352 | 0.043 |
| **Error (Trials)** | 16.982 | 147 | 0.11552 | // | // |

**Supplementary Table 2.** Two-way repeated-measures ANOVA for peak amplitude across Genotype and Trials under anesthesia. Trials correspond to stimulus sets (4 trials per set).

|  | **SumSq** | **DF** | **MeanSq** | **F** | **pValue** |
|---|---|---|---|---|---|
| **Genotype** | 0.975 | 1 | 0.974 | 0.179 | 0.68 |
| **Error** | 43.45 | 8 | 5.431 | // | // |
| **Trials** | 0.558 | 3 | 0.186 | 0.442 | 0.63 |
| **Genotype × Trials** | 0.871 | 3 | 0.290 | 0.689 | 0.50 |
| **Error (Trials)** | 10.12 | 24 | 0.421 | // | // |

**Supplementary Table 3.** Linear mixed-effects model for each propagation index across Genotype, Brain state and Hemispheres followed by FDR correction.

|  | **F Genotype** | **P Genotype** | **F State** | **P State** | **F Hemisphere** | **P Hemisphere** | **F Interaction** | **p Interaction** |
|---|---|---|---|---|---|---|---|---|
| **Completeness** | 0.07 | 0.95 | 5.01 | 0.01 | 0.017 | 0.93 | 0.0005 | 0.98 |
| **Clustering** | 0.0001 | 0.95 | 7.09 | 0.001 | 0.006 | 0.93 | 0.072 | 0.98 |
| **Correlation** | 0.0003 | 0.95 | 7.51 | 0.001 | 0.024 | 0.93 | 0.03 | 0.98 |
| **Amplitude** | 0.006 | 0.95 | 1.41 | 0.71 | 0.081 | 0.93 | 0.25 | 0.98 |

